# From In Silico to In Vitro: Modelling a Direct Current Stimulation System for Motoneuron Cultures

**DOI:** 10.64898/2026.12.08.771979

**Authors:** Leonor de Oliveira Pires, Marta Krūmiņa, Bartosz Wasicki, Liliana Brambilla, Chiara Flora Valori, Daniela Rossi, Marcin Bączyk, Sofia Rita Fernandes

## Abstract

Trans-spinal direct current stimulation (tsDCS), a non-invasive neuromodulation technique delivered through low intensity direct currents, has been considered as a non-pharmacological treatment for motor disorders, such as amyotrophic lateral sclerosis (ALS). The effects of tsDCS on ALS are investigated at different scales, from *in vivo* animal models to human studies, but the mechanisms of action remain unclear. An isolated biophysical understanding of tsDCS effects at neuronal level can be investigated by applying DC stimulation (DCS) to human induced pluripotent stem cell (iPSC)-derived motoneurons (MNs) in an *in vitro* apparatus. As a targeted approach needs to be designed, computational finite element method (FEM) models combined with neuron-scale modelling support the optimization of the experimental protocol.

This paper proposes a macro-to-micro scale computational framework to design an *in vitro* DCS system for iPSC-derived MN. FEM-based models of two systems were considered: (1) Petri dish-only apparatus (for estimation of culture medium electrical conductivity) and (2) Petri dish + microfluidic device. Experimental validation was conducted through DCS-induced voltage deflection measurements. The electric field (EF) calculated on the Petri dish + microfluidic device system model was imported into a multi-compartment model of cat MN.

The macro-scale FEM model resulted in consistent EF predictions, with 17-37% relative difference from experimental values. In the neuronal model, polarity and amplitude-dependent changes in excitability are observed, with no direct axonal recruitment of MNs.

We conclude that this *in silico-in vitro* approach predicts meaningful subthreshold modulation, supporting the use of *in vitro* approaches to investigate the effects of DCS.

## Introduction

Trans-spinal direct current stimulation (tsDCS) is a spinal cord (SC) stimulation technique where low intensity direct currents (DC) are non-invasively delivered through skin electrodes to modulate the excitability of neurons and non-neuronal cells embedded in spinal circuits (1–3). TsDCS has shown therapeutic potential in improving motor function recruitment (4,5), pain modulation (6,7) and facilitating dynamic balance control following spinal cord injury (8). Furthermore, it has been considered as a non-pharmacological approach for amyotrophic lateral sclerosis (ALS) (9). ALS is a severe and fatal motoneuron (MN) disorder with limited therapeutic options and a survival prognosis of 3 to 5 years (10). Current pharmacological treatments are limited, providing only modest benefits and failing to delay disease progression (11). In the majority of cases, ALS occurs sporadically, while ∼5-10% of instances are caused by mutations in different genes, including *SOD1* (Superoxide dismutase 1), *C9orf72* (open reading frame 72 on chromosome 9) and *TARDBP* (Trans-Activation Response DNA-binding protein, coding for the protein TDP-43) (12). The identification of mutations in such genes allowed the generation of several transgenic models of the disease, which mimic multiple aspects of the human pathology.

The effectiveness of tsDCS in ALS was investigated at different scales, from *in vivo* animal models to human studies. In ALS patients, a randomized sham-controlled trial of cortico-spinal transcranial direct current stimulation significantly improved muscle strength, quality of life, and caregiver burden, alongside restoration of intracortical connectivity and reduced neurofilament light levels (13). Extensive investigations performed in the SOD1-G93A mouse model of ALS showed that tsDCS facilitated Ia excitatory postsynaptic potentials (EPSPs) in spinal MNs, with repeated anodal application inducing polarity-specific synaptic plasticity and upregulation of GluR4 subunits of the AMPA receptor (14,15), potentially indicating a mechanistic link between tsDCS altered MN excitability and ALS progression. On the other hand, an investigation conducted in the same disease model under the same tsDCS conditions showed a lack of changes in intrinsic MN excitability following acute anodal tsDCS likely due to poor current density within the ventral horns of the SC. The authors emphasize that this inappropriate targeting of neuronal components in the SC could be the major issue underlying the lack of effectiveness of the technique. Therefore, proper preparation, including the creation of a functional model reflecting the spread of tsDCS-induced current, should constitute the first step of any investigation related to this technique (16).

To provide an isolated mechanistic understanding of the tsDCS effects on the spinal circuits affected by ALS, *in vitro* studies emerge as a relevant complement. By applying DC stimulation (DCS) to MN cultures derived from induced pluripotent stem cells (iPSCs) in an *in vitro* apparatus (17,18), mechanistic investigation that is otherwise difficult to isolate in living systems becomes feasible. Importantly, it was found that iPSC-derived MNs carrying *TARDBP* or *C9orf72* disease mutations display hyperexcitability at early stages, followed by hypoexcitability and loss of synaptic activity, an electrophysiological hallmark observed in ALS patients and animal models (19). This disease-valid phenotype suggests that this approach represents a promising platform to investigate how DCS may modulate neuronal excitability in ALS.

Computational models of spinal DC stimulation are based on tridimensional (3D) digital twins of the biological target, e.g. human (20–22), cat (23), mouse (24,25). The biophysical effects of tsDCS are deduced from the calculation of the electric field (EF) induced in the SC based on finite element method (FEM) computation. This enables optimization of stimulation settings, such as electrode arrangement and current intensity (22). A FEM approach can be further developed by adding neuron-level mathematical modelling. Multi-compartment neuron models translate the EF predicted at macro-scale, i.e. within SC volume, into membrane and synaptic-level effects of DCS (26,27). This macro-to-micro scale modelling pipeline is established in pre-clinical modelling studies where DC is applied to the SC in distinct biological species, such as dog (28), cat (29), rat (30,31) and mouse (24).

Considering the above, the aim of this study is to develop a computational FEM model, capable of simulating *in vitro* tsDCS-like treatment, with inclusion of neuron-scale modelling. We aim to obtain a somato-axonal current direction matching a rostro-caudal tsDCS electrode arrangement previously determined in *in silico* + *in vivo* studies on healthy humans (32) and on the SOD1-G93A mouse model of ALS (25).

Two FEM models of distinct *in vitro* configuration were analyzed: (1) Petri dish-only apparatus and (2) Petri dish and eNUVIO OMEGA-4 microfluidic device aimed for *in vitro* neuronal polarization and co-culture studies (https://enuvio.com/neuronal-co-culture-devices).

Experimental validation through DCS-induced voltage deflection measurements at both considered configurations were performed. Finally, the macro-scale EF from the Petri dish + eNUVIO OMEGA-4 device system was used as input to a multi-compartment model of a fatigue-resistant (FR) cat MN (33,34), since F-type MNs have higher vulnerability in ALS (9). This framework supports the design of *in vitro* studies of the mechanistic effects of (ts)DCS in ALS, while remaining scalable to other cell types and neurodegenerative diseases.

## Methods

### 3D computational model of the in vitro system

#### Model Design

Two FEM models of different *in vitro* configurations were designed. For the baseline configuration, the model comprised a Petri dish filled with culture medium (CM), into which two stainless steel electrodes were placed to deliver DC. This simpler geometry allowed characterization of the EF distribution in the absence of any microfluidic device, and estimation of CM electrical conductivity (see *Electric properties of materials*).

The more complex configuration extended this baseline by incorporating eNUVIO OMEGA-4 device. Measures and dimensions followed the device geometry in the user’s guide (https://enuvio.com/tele/2025/04/OMEGA-4-User-Guide-v2.4.2.pdf), with additional information obtained by physical measurements of the different components of the device. In this configuration, the device was placed inside the Petri dish and filled with CM to allow the passage of DC to the MN culture inside the chambers.

Both systems were modelled using the CAD module from COMSOL Multiphysics 5.2 (www.comsol.com), which allows to design 3D geometries and convert these into physics-based meshes suitable for electric simulations. The eNUVIO OMEGA-4 device model was designed with five domains: Petri dish (polystyrene); CM; Device (PDMS: polydimethylsiloxane) with 2×2 chambers, each with 70 microchannels; borosilicate (b.) glass coverslip base; two electrodes (Fig. 1). In both configurations, the electrodes were modelled as thin rectangular sheets. Table 1 summarizes the dimensions of each domain. The chambers and microchannels were modelled with the dimensions indicated in Fig. 1.

**Fig. 1.**
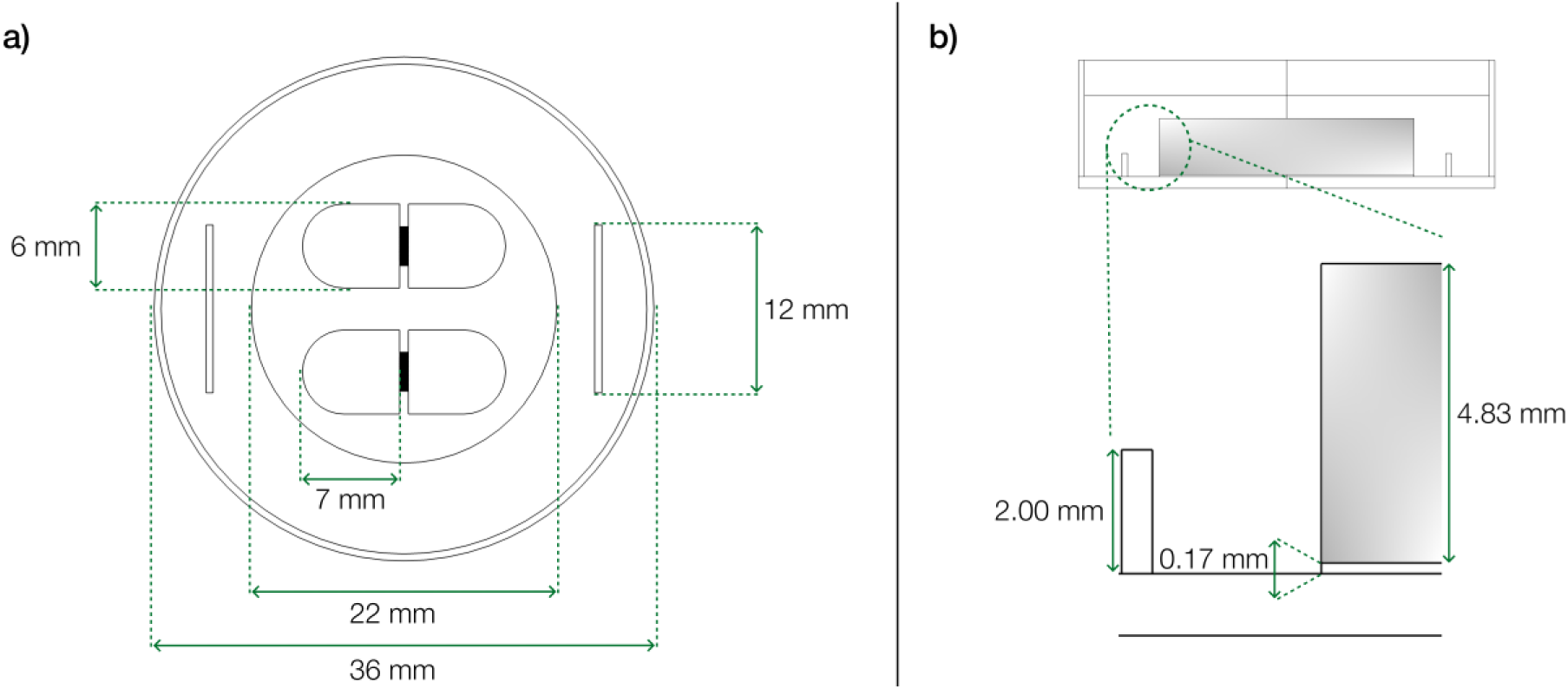
Illustration of the tridimensional (3D) model of the in vitro set up (eNUVIO OMEGA-4 microfluidic chamber, Petri dish and electrodes) with relevant dimensions. (a) Top view of the setup; (b) side view of the geometry and dimensions.

**Table 1.** Geometric dimensions of each domain represented in the tridimensional (3D) model of the in vitro system.

| ***In vitro* system** | **Diameter (mm)** | **Height (mm)** | **Wall thickness (mm)** |
|---|---|---|---|
| Petri dish | 36.00 | 10.00 | 1.00 |
| CM | 35.00 | 7.00 | - |
| Device (PDMS) | 22.00 | 4.83 | - |
| Coverslip base (b.glass) | 22.00 | 0.17 | - |
| **Electrodes** | **Length (mm)** | **Height (mm)** | **Thickness (mm)** |
| Anode/Cathode | 12.00 | 2.00 | 0.50 |

Petri dish-only FEM model contains 1.12 x 10^6^ 3D elements (tetrahedra), with average element quality (skewness) of 0.68 (minimum = 0.24). The more complex model has 3.59 x 10^7^ tetrahedra and average element quality of 0.43 (minimum = 0.01).

#### Electric properties of materials

Most electrical properties of materials were assigned according to the COMSOL material library and literature-based values used in previous studies of *in vitro* DC applications (35,36). Relative permittivity was set to 1 for all materials, since its value will have a negligible contribution to the effects for low-frequencies, according to the quasi-static approximation (37). Electrical conductivity values are summarized in Table 2.

**Table 2.** Materials and electrical conductivity of each domain represented in the model of the in vitro system.

| ***Domain*** | **Material** | **Electrical conductivity (S/m)** | **Source** |
|---|---|---|---|
| Petri dish | Plastic (polystyrene) | 6.70 x 10<sup>-14</sup> | (Meneses et al., 2022) |
| CM | - | 0.99 | * |
| Device | PDMS | 2.50 x 10<sup>-14</sup> | (Mark, 1999) |
| Coverslip base | B. glass | 1.00 x 10<sup>-14</sup> | COMSOL Material Library (silica glass) |
| Electrodes | Stainless steel | 4.03 x 10<sup>6</sup> | (Meneses et al., 2022) |

\*The estimation of the CM conductivity is presented in *Results, Petri dish-only system: CM conductivity estimation, FEM macro-scale model and experimental validation.*

The electrical conductivity of CM was estimated based on experimental voltage deflection measurements obtained from the Petri-dish only apparatus. Six experimental conditions were simulated (see *In vitro experimental procedures and validation, EF distributions experimental measurements*), combining three current intensities (10, 70, and 100 µA) with two stimulation polarities (anodal and cathodal). For each condition, the EF was estimated by performing a linear regression on the experimental voltage deflection profile obtained from sharp microelectrode (see *In vitro experimental procedures and validation, EF distributions experimental measurements*), with the slope of this regression taken as the absolute EF value (V/m).

The current density (J, A/m²) for each condition was determined through computational simulations replicating the corresponding experimental configuration. Electrical conductivity (σ) was then calculated for each condition using Ohm’s law: σ = J / EF (see *In vitro experimental procedures and validation*).

To obtain a single conductivity value for the CM, a weighted mean was computed across all six conditions, weighing each individual estimate by the inverse of its standard error (SE) - equations 1 and 2. This resulted in a final weighted mean conductivity of 0.99 S/m, which was assigned to the CM domain in all simulations, as indicated in Table 2.

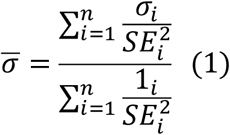

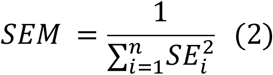

#### Considerations on tsDCS effects to reproduce in silico

The target EF for the *in vitro* simulations was based on a tsDCS study in healthy human subjects. The group combined computational modeling and experimental methods to find the optimal tsDCS electrode montage for maximizing the EF in the lumbar spinal cord and dorsal root ganglia (DRG), and to assess its effects on MN excitability (32). It was predicted a tsDCS-induced EF magnitude of 0.57 V/m in the lumbar spinal grey matter (GM) (L3 segment) when applying 4 mA with rectangular saline-soaked-sponge electrodes, dorsally placed over T8 and L2 vertebral spinal processes (32). With this montage, a statistically significant increase in H-reflex amplitude at 0.1 Hz was observed, following cathodal tsDCS, suggesting neuromodulation of lower MN (LMN). Given that this model-guided montage resulted in observed neuromodulation, 0.57 V/m was considered the EF value to be reproduced within the microfluidic chambers in the present study.

Following the methodology described below in *Computational simulations of DCS in the in vitro system*, currents of 10, 70, and 100 μA were simulated to determine the intensity that would most closely produce a mean x-axis EF component (EFx) of 0.57 V/m inside the chambers. This approach allows translation of an experimentally observed neuromodulator EF into our proposed *in vitro-in silico* model.

#### Computational simulations of DCS in the in vitro system

The AC/DC module of COMSOL Multiphysics 5.2 was used to predict the EF within both volume conductor models obtained as described in *Model design*. Simulations were performed for both configurations (Petri dish-only apparatus and including eNUVIO OMEGA-4 device), using the same longitudinal electrode placement (Fig. 1.A). Stimulation intensity (I) at electrodes was set using the floating potential condition, which adjusts the electric potential to keep the current intensity constant in the electrodes’ surfaces.

As described in *Considerations on tsDCS effects to reproduce in silico,* currents of 10, 70, and 100 μA were simulated. Simulations were performed for a single polarity (anodal), as reversing the current direction in computational simulations of DCS solely inverts the sign of the EF without affecting its magnitude. FEM-based simulations were performed with the stationary GMRES solver. All operations were carried out on a laptop equipped with an NVIDIA RTX 2000 Ada GPU, a 13th Gen Intel® Core™ i7-13800H processor, 32 GB RAM, and a 64-bit operating system. Solution time and number of degrees of freedom (DOF) were for Petri dish-only model, 9 seconds and 1.67 x 10^5^ DOF, for eNUVIO OMEGA-4 device model, 363 seconds and 4.81 x 10^6^ DOF.

### In vitro experimental procedure and validation

#### EF distribution experimental measurements

The simulated DCS-evoked EF was further verified by sharp microelectrode recordings, with voltage deflection measurements performed within the *in vitro* system with and without the eNUVIO OMEGA-4 device. For that, the system was filled with 5 mL of CM, and the DCS stimulating electrodes (12 x 2 x 0.5mm) were positioned in line with the model settings, keeping parallel alignment and equal immersion (Fig. 1). Then a recording glass microelectrode (1.0 - 1.5 µm tip diameter; 15 - 20 MΩ) was driven 5000 µm below the CM surface, as close as possible to the DCS-type determining electrode.

Baseline voltage was recorded for 2 minutes to ensure no “drift” during the measurements. Afterwards, DCS at a current intensity of 10, 70 and 100 µA was turned on, and the voltage shift was recorded for each current intensity for 2 minutes before turning the current off. The microelectrode was then advanced stepwise toward the opposite electrode. The eNUVIO OMEGA-4 microchannel zone was excluded from the measurement, as it was impossible to descend the microelectrode into the microchannels.

#### Statistical analysis of the in vitro electric field distribution

The data gathered by sharp electrode recordings were analyzed and visualized using R-Studio 2024.04.02 (Posit Software, PBC). The normality of the data distribution was verified using the Shapiro-Wilk test. As all the data met the criteria for the normal distribution (p>0.05), the coefficient of determination (R^2^) was used to evaluate the correlation between voltage deflection and distance from the tsDCS-type determining electrode in a straight line towards the opposite electrode. The above-mentioned calculations were performed using built-in RStudio functions. Voltage shift to distance dependency plots were used using the “ggplot2” package (38). The significance level for the correlation was set at p<0.05.

#### Spatial Reference Conventions for Experimental and Computational Measurements

Two different spatial reference frames referring to the longitudinal position (x) along the *in vitro* system were used. For the computational model, the variable x_comp_ denotes the distance measured from the outer edge of the Petri dish. For experimental measurements, x_exp_ denotes the distance from the recording microelectrode to the DCS anode.

The computational region of interest (ROI) is defined broadly based on modelling criteria, while the experimental region comprises the available measurement points falling within it.

When comparing computational and experimental results, the following ROIs were analyzed:

(1) Petri dish only setting: region where the current density is approximately constant in the computational model: x_comp_ = [8.500, 26.500] mm, x_exp_ = [5.560, 20.400] mm; height at z_comp_ = z_exp_ = 1.000 mm (5.000 mm below the CM surface); chamber midline y_comp_ = y_exp_ = 4.505 mm;

(2) eNUVIO OMEGA-4 device + Petri dish setting: region corresponding to the microfluidic chambers: x_comp_ = [9.590, 24.200] mm, x_exp_ = [5.560, 20.176] mm; height at z_comp_ = z_exp_ = 2.000 mm (5.000 mm below the CM surface); chamber midline y_comp_ = y_exp_ = 4.505 mm.

#### Comparison of simulated and experimentally measured EF

Validation of the computational models of both Petri dish-only and eNUVIO OMEGA-4 settings was performed by comparing the measured voltage gradient with the EF calculated by the model in the x-axis direction (EFx). Two validation methods were employed:

(1) mirroring the experimental protocol, the electric potential (EP) calculated by the computational model was plotted along a longitudinal axis, and used linear regression to determine the EFx;

(2) computing the length-weighted EFx over the ROIs designated in *Spatial Reference Conventions for Experimental and Computational Measurements* and comparing directly against experimental linear regression values. Arithmetic mean EFx at chambers and microchannels regions were individually calculated, and the overall EFx was computed considered each region’s length-based contribution: chambers’ total considered length is 13.970 mm and microchannels’ is 0.640 mm.

The agreement between computational and experimental values was quantified by the relative difference:

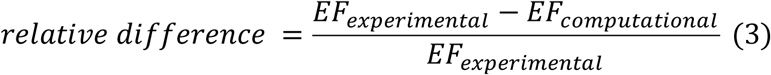

### Multi-compartment neuron mathematical modelling

#### Morphological and biophysical properties

To model the influence of the predicted EF distribution on MN electrophysiology, we used a 3D morphologically realistic computer model of a FR medial gastrocnemius (MG) cat MN (cell 43/5, (33)), which was based on the model developed by Mousa & Elbasiouny (2020) (34).

The model includes a dendritic tree, a soma and an initial segment. The passive biophysical properties were set to match published values (39,40). Specific membrane resistance (Rm) for the soma and initial segment was set to 225 Ω.cm^2^, and for the dendrites to 11,000 Ω.cm^2^. The specific membrane capacitance (Cm) was set to 1 μF/cm^2^ and the specific axial resistance (Ra) to 70 Ω.cm for all compartments. Somatic and initial segment ion channels include fast and persistent sodium channels, delayed rectifier and calcium activated potassium channels, and N-type calcium channels, while dendritic ion channels include L-type calcium channels and small conductance calcium dependent potassium channels.

A detailed description of the biophysical properties and verification is provided by Mousa & Elbasiouny (2020) (34). Additionally, we added a myelinated axon, which was based on a model developed by McIntyre & Grill (2002), and modified to fit the eNUVIO’s OMEGA-4 device geometry. The axon fiber diameter was set to 10 μm, with 8 nodes of Ranvier and a total length of 8.149 mm. Simulations were run on a Linux desktop (4vCPU-8GB-CEPH, disksize 80), using NEURON simulation environment, v 8.2.6 (41), with solution time of 32 minutes for each stimulation condition.

#### Implementation of the extracellular electric field

The neuron model was aligned with the eNUVIO OMEGA-4 device geometry, and five different placements were tested (Fig. 2). First, with the cell body at the bottom center of the first chamber (x_exp_ = 9.06 mm, y_exp_ = 4.505 mm, z_exp_ = 1.415 mm, Fig. 2. A.3.) and the axon extending through the microchannels to the second chamber. Second and third, with the entire cell shifted to the left side of the chamber (y_exp_ = 5.505 mm, Fig. 2 A.1.; y_exp_ = 5.005 mm, Fig. 2 A.2.) and fourth and fifth the cell shifted to the right side (y_exp_ = 3.505 mm, Fig. 2 A.4.; y_exp_ = 4.005 mm, Fig. 2 A.5.). EP was calculated in the center of each compartment using trilinear-interpolation based on the previously calculated EP data and implemented in the NEURON model using the *e_extracellular* mechanism.

**Fig. 2.**
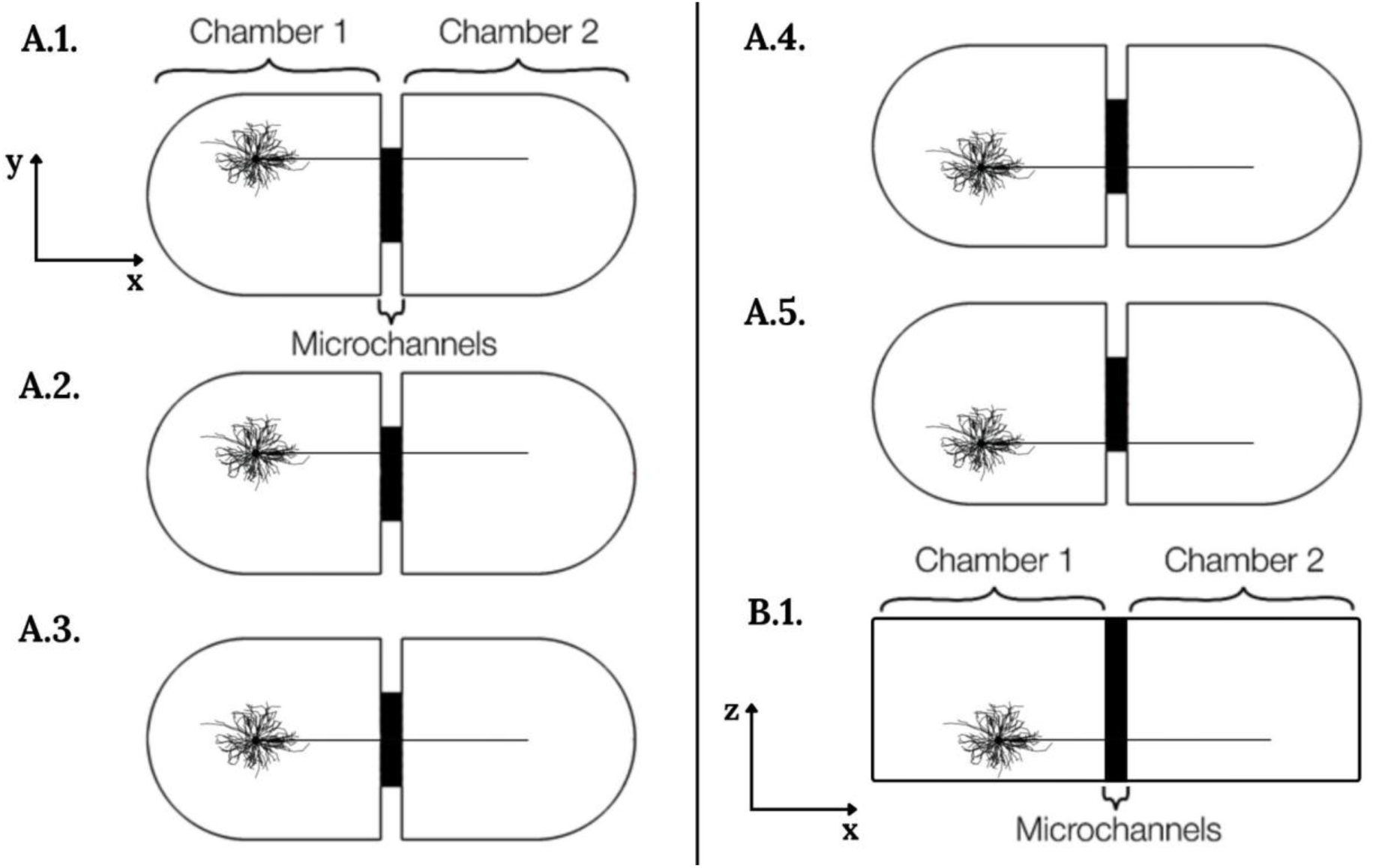
Schematic representation of the morphologically realistic MN model positioning within eNUVIO OMEGA-4 device. A1–A5 show the x–y (top-view) projections corresponding to left, center, and right lateral placements within Chamber 1. B1 shows the x–z (side-view) projection corresponding to the vertical placement within the chamber height. In all placements, the soma and dendritic tree were located in Chamber 1, while the axon extended through the microchannel region toward Chamber 2. The B1 x –z projection is shared by all A placements, resulting in five unique neuronal placements in total.

#### Morphological and biophysical properties

Electrophysiological properties of MN excitability were simulated *in silico*. The following properties were selected due to their relevance in neuromodulator interventions, such as tsDCS. Rheobase was determined as a minimal current intensity necessary to produce MN action potential (AP) using a 1s long pulse (42,43). Plateau input resistance (Rin) was calculated from the slope of the current–voltage relationship generated by applying 500 ms subthreshold square pulses ranging from −0.1 to +0.1 nA. For each current step, the change in somatic membrane potential at the end of the pulse relative to the resting voltage was measured and plotted against the injected current. A linear regression was then fitted to the current–voltage data, and its slope was taken as Rin (44). Frequency-current (F-I) gain was calculated by measuring the slope of the linear part of the frequency-current relationship evoked by intracellular injection of triangular ramp current with peak amplitude 15 nA and duration 10 s (45).

#### Data analysis

Data preprocessing and statistical analyses were performed in Python using custom scripts implemented in a Jupyter Notebook. Electrophysiological variables were standardized using z-score normalization 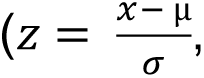 where x is the value of the parameter, μ is the mean and σ is the standard deviation), to ensure equal contribution of features with different measurement scales. No-field conditions were retained during principal component analysis (PCA) and clustering to evaluate whether weak stimulation conditions deviated from baseline electrophysiological state.

PCA was performed with scikit-learn (https://scikit-learn.org) using standardized excitability related electrophysiological variables to reduce dimensionality and identify dominant axes of variation across stimulation conditions (46–48). Electrophysiological variables used included rheobase, Rin, latency to peak, resting membrane potential, F-I gain and recruitment current on a triangular ramp.

The first two principal components (PC1 and PC2) were retained for visualization and interpretation based on explained variance. Variable loading matrices were examined to determine the contribution of individual electrophysiological features to each principal component.

Stimulation conditions were projected into PCA space and visualized based on stimulation polarity and amplitude.

To determine whether stimulation conditions segregated into distinct electrophysiological states, unsupervised k-means clustering was performed on the PCA-transformed feature space. This multivariate classification approach was conceptually guided by previous electrophysiological state-space analyses and neuronal subtype classification studies (46–48).

Cluster solutions ranging from k = 2 to k = 6 were evaluated using multiple cluster quality metrics, including: Silhouette score (49), Calinski–Harabasz index (50) and Davies–Bouldin index (51). The optimal number of clusters was selected based on maximal cluster separation and biological interpretability. Cluster centroids were projected onto PCA space to visualize relationships between stimulation conditions and electrophysiological states. To determine whether the observed clustering structure differed significantly from random organization, permutation testing was performed on silhouette scores. Sample labels were randomly shuffled across iterations to generate null distributions against which observed clustering performance was compared. Associations between cluster identity and stimulation parameters were evaluated using chi-square contingency analysis. To quantify correspondence between clustering structure and stimulation metadata, the following similarity metrics were calculated: Adjusted Rand Index (ARI) (52) and Normalized Mutual Information (NMI) (53). Permutation-based significance testing was used to evaluate statistical significance of clustering associations (54). All statistical analyses and visualizations were generated in Python using the following libraries: NumPy, pandas, scikit-learn, SciPy, matplotlib and seaborn.

## Results

### Petri dish-only system: CM conductivity estimation, FEM macro-scale model and experimental validation

CM electrical conductivity was determined using the methods described in *Methods, 3D computational model of the in vitro system, Electric properties of materials*. Simulations of the Petri dish-only configuration were used to estimate the x-component of the current density (J_x_) within the spatial range of x_comp_ = [8.5, 26.5] mm. This range was selected because it is where J is more stable in the computational model and where voltage deflection was experimentally measured. The estimated J_x_ values were 0.065 A/m² (Standard Error of the Mean, SEM = 0.0003 A/m²) for 10 µA, 0.453 A/m² (SEM = 0.002 A/m²) for 70 µA, 0.648 A/m² (SEM = 0.003 A/m²) for 100 µA. CM conductivity was estimated as the weighted mean of σ for each condition: 0.99 S/m, SEM = 0.01 S/m (Table 3).

**Table 3.** Parameters for calculating σ(CM) under anodal and cathodal stimulation (10, 70, and 100 µA). EFx was obtained from the absolute slope of a linear regression of voltage measurements. σ was calculated as the ratio of J to the EF. Individual and weighted mean σ values are reported with their respective standard errors (SE).

| ***I<br>(µA)*** | ***Polarity*** | ***EFx<br>(V/m, experimental linear regression)*** | ***J<br>(A/m<sup>2</sup>)*** | ***σ (S/m) = J/E*** | ***SE (σ) (S/m)*** | ***Weighted mean (S/m)*** |
|---|---|---|---|---|---|---|
| 10 | Anodal | 0.074 | 0.065 | 0.87 | 0.07 | 0.99<br>(SEM = 0.01) |
|  | Cathodal | 0.069 |  | 0.93 | 0.13 |  |
| 70 | Anodal | 0.464 | 0.453 | 0.98 | 0.02 |  |
|  | Cathodal | 0.442 |  | 1.03 | 0.02 |  |
| 100 | Anodal | 0.668 | 0.648 | 0.97 | 0.02 |  |
|  | Cathodal | 0.636 |  | 1.02 | 0.03 |  |

In the Petri dish-only FEM model, EF presents a nearly uniform spatial distribution along the longitudinal (axonal) axis (Fig. 3 A). EFx mean at z = 1.000 mm reached 0.065 V/m for 10 µA, 0.457 V/m for 70 µA and 0.653 V/m for 100 µA.

**Fig. 3.**
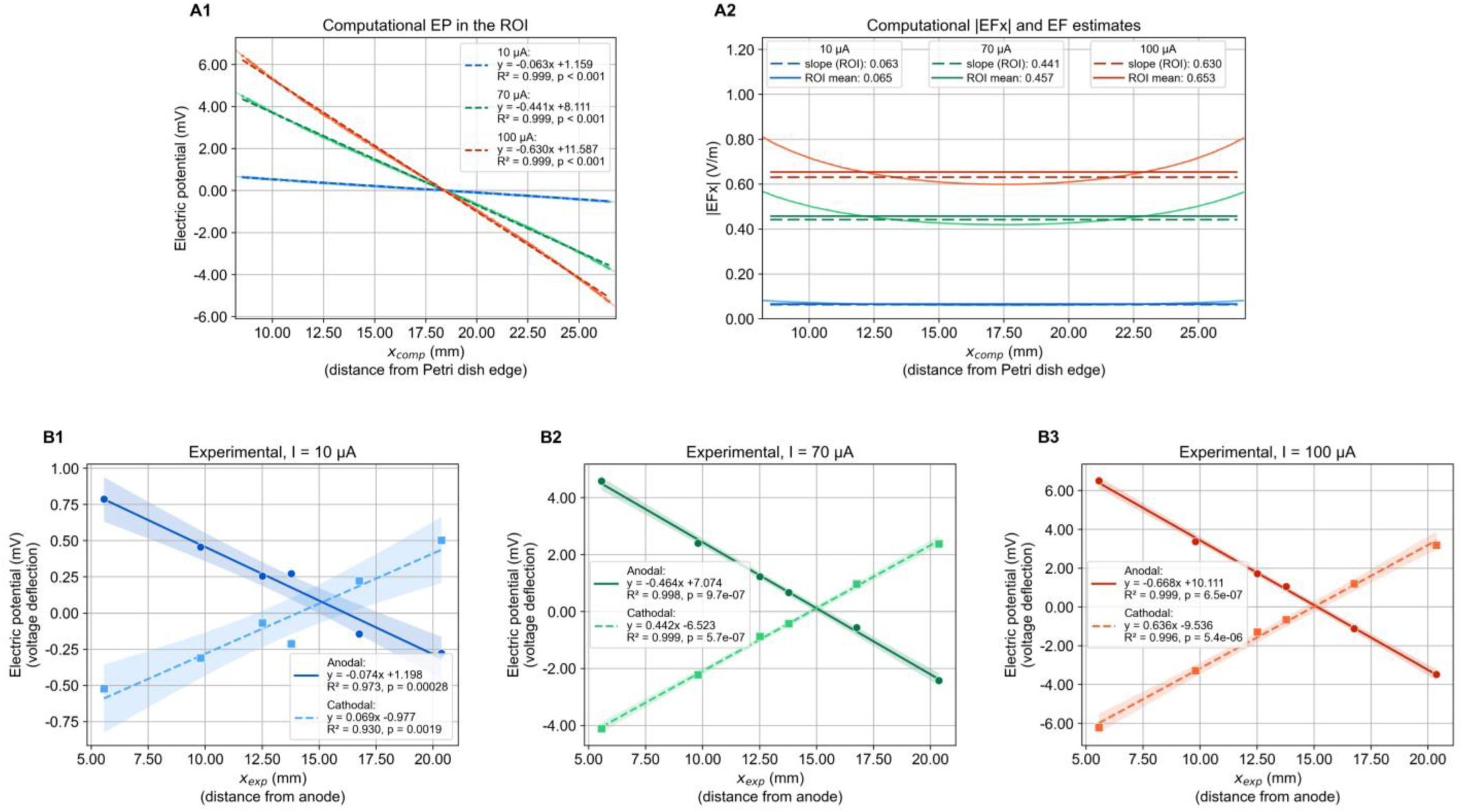
Petri-dish only computational model and experimental validation. All data are reported at z = 1.0 mm as a function of longitudinal position (x) (x_exp_ = [5.56, 20.4] mm, within the computational model reference x_comp_ = [8.5, 26.5] mm). In panels A1-2, points are COMSOL-derived nodal values. Where regression is shown, solid/colored lines are linear fits with the corresponding equation (y = EP), R², and p-value. Shaded bands are 95% confidence intervals on the fit. The slope of each trendline represents an estimated EFx.

Electrophysiological measurements were performed to ensure that the computational predictions accurately reflected the real-world behavior of the DCS-evoked current. Figure 3.B shows the dependencies between the voltage deflection and the distance from the active electrode. Closer to the anode, a strong depolarization (positive shift) was observed in anodal stimulation (Fig. 3. B1-3). This depolarization gradually diminished with distance from the anode and eventually transitioned into a hyperpolarization (negative shift). As expected, we observed a similar behavior in cathodal stimulation, in the opposite direction. A significant linear relationship between voltage deflection and the distance from the tsDCS-type determining electrode was observed for all three current intensities and both anodal and cathodal tsDCS (Fig. 3: R^2^ ≥ 0.930, p ≤ 0.0019).

Validation with experimental data was performed applying both methods described in *Results, In vitro experimental procedure and validation, Comparison of simulated and experimentally measured EF* on the designated ROI, x_comp_ = [8.5, 26.5] mm (Table 4). The computational model aligns reasonably well with experimental realistic behavior, as indicated by the absolute values of relative differences up to 0.15 (Table 4). A slight overestimation in experimental values is observed, particularly at 10 µA. This is attributed to the fact that the standard error of the linear regression (0.008 for anodal stimulation, 0.01 for cathodal stimulation – Fig. 3.B1-3) is on a similar order of magnitude as the calculated slope (0.059 for anodal stimulation, 0.063 for cathodal stimulation – Fig. 3.B1-3) indicating a higher level of uncertainty in the measurement at this lower current. The close agreement between the two computational measures supports the internal consistency of the *in silico* model.

**Table 4.** Experimental versus computational EFx values in Petri dish only (Top) and eNUVIO OMEGA-4 device + Petri dish (Bottom) models under six stimulation conditions. EFx values are expressed as experimental absolute linear regression slopes (A,D), computational absolute linear regression slopes (B, E), (overall) computational mean EFx (C, F), computational mean EFx (eNUVIO OMEGA-4 chambers) (G), computational mean EFx (eNUVIO OMEGA-4 microchannels) (H). A/B, A/C D/E, D/F, D/G, D/H indicate relative differences (equation 3) between experimental and computational measurements.

| ***I (µA)*** | ***Polarity*** | ***EF (V/m) - along x direction \| Petri dish-only*** |  |  |  |  | ***Relative difference*** |  |  |  |
|  |  | ***A. Experimental (linear regression)*** | ***B. Computer (linear regression)*** | ***C. Computer (mean EFx)*** | ***-*** | ***-*** | ***A/B*** | ***A/C*** | ***-*** | ***-*** |
|---|---|---|---|---|---|---|---|---|---|---|
| 10 | Anodal | 0.074 | 0.063 | 0.065 | - | - | 0.15 | 0.12 | - | **-** |
|  | Cathodal | 0.069 |  |  |  |  | 0.09 | 0.06 | - | **-** |
| 70 | Anodal | 0.464 | 0.441 | 0.457 | - | - | 0.05 | 0.01 | - | **-** |
|  | Cathodal | 0.442 |  |  |  |  | 0.00 | -0.04 | - | **-** |
| 100 | Anodal | 0.668 | 0.630 | 0.653 | - | - | 0.06 | 0.02 | - | **-** |
|  | Cathodal | 0.636 |  |  |  |  | 0.01 | -0.03 | - | **-** |
| ***I (µA)*** | ***Polarity*** | ***EF (V/m) - along x direction \| eNUVIO OMEGA-4 device + Petri dish*** |  |  |  |  | ***Relative difference*** |  |  |  |
|  |  | ***D. Experimental (linear regression)*** | ***E. Computer (linear regression)*** | ***F. Computer (mean EFx): Overall*** | ***G. Computer (mean EFx): Chambers*** | ***H. Computer (mean EFx): Microchannels*** | ***D/E*** | ***D/F*** | ***D/G*** | ***D/H*** |
| 10 | Anodal | 0.050 | 0.044 | 0.042 | 0.034 | 0.204 | 0.12 | 0.17 | 0.32 | 3.06 |
|  | Cathodal | 0.066 |  |  |  |  | 0.33 | 0.37 | 0.48 | 2.10 |
| 70 | Anodal | 0.411 | 0.309 | 0.292 | 0.240 | 1.426 | 0.25 | 0.29 | 0.42 | 2.47 |
|  | Cathodal | 0.440 |  |  |  |  | 0.30 | 0.34 | 0.45 | 2.24 |
| 100 | Anodal | 0.615 | 0.442 | 0.417 | 0.343 | 2.037 | 0.28 | 0.32 | 0.44 | 2.31 |
|  | Cathodal | 0.604 |  |  |  |  | 0.27 | 0.31 | 0.43 | 2.37 |

#### A1. Computational EP at 10, 70, and 100 µA. A2. Computational EFx at 10, 70, and 100 µA

*Horizontal dashed lines indicate the arithmetic ROI mean of |EFx|. **B. Experimental EP under six distinct conditions:** three current intensities (10, 70, 100 µA – B1, B2, B3), and two polarities (anodal and cathodal)*.

### Petri dish + eNUVIO OMEGA-4 device system: FEM macro-scale model and experimental validation

The spatial distribution of the EF magnitude within the microfluidic device, for all simulated currents, is presented in Fig. 4. The EF is primarily oriented along the x-axis, following the microchannels and wrapping around the insulating PDMS structure. The field shows spatial heterogeneity, particularly along the z-axis (Fig. 4), with maximum values occurring near the CM surface and at the periphery of the chambers. 10 µA simulation resulted in a negligible EF that scarcely reached the 0.1-0.2 V/m range. This current intensity was considered insufficient for achieving the designated experimental EF target of 0.57 V/m.

**Fig. 4.**
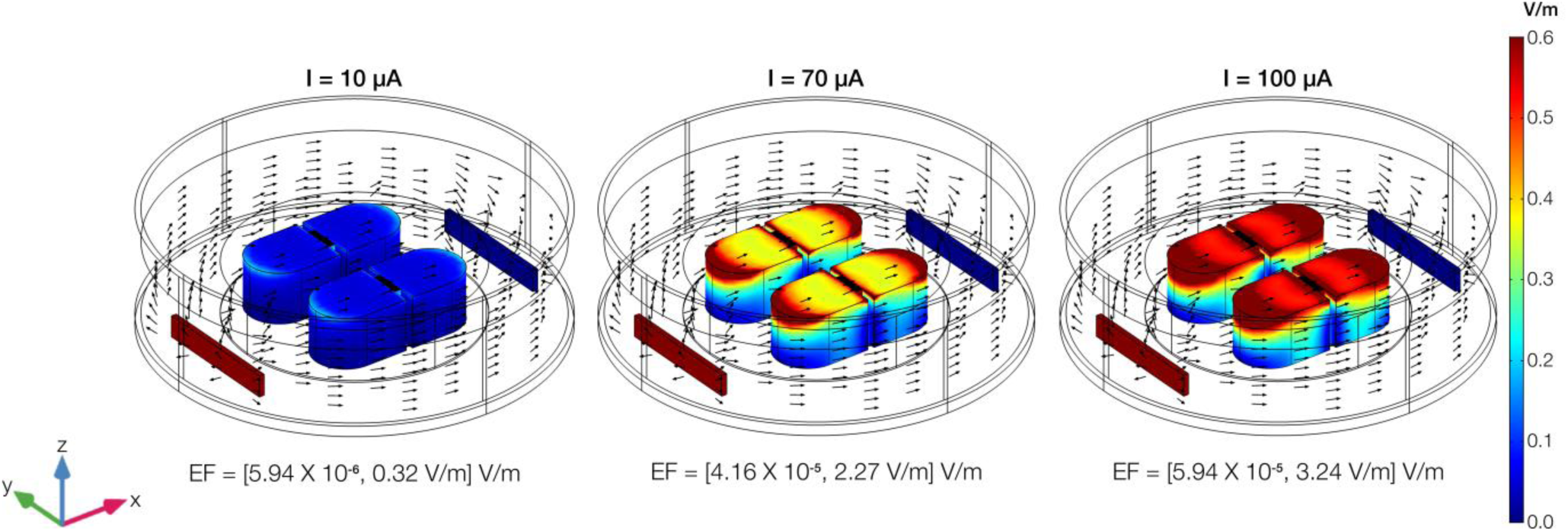
EF distribution in the complete microfluidic model. The simulations compute the magnitude and orientation of the EF for applied currents of 10 µA (left), 70 µA (center), and 100 µA (right). EF is primarily oriented along the x-axis, following the microchannels and wrapping around the insulating PDMS structure. The black arrows indicate the EF orientation, with the anode and cathode represented in red and blue, respectively. The color scale on the right indicates the EF magnitude (V/m), and the minimum and maximum values for each simulation are noted below each plot.

A pronounced current focusing effect within the microchannels is observed, where the mean EFx reach 0.204 V/m for 10 µA, 1.426 V/m for 70 µA and 2.037 V/m for 100 µA. These values represent a 6-fold increase over the mean EFx inside the chambers (at z_comp_ = 2.000 mm, y_comp_ = 4.505 mm, 9.590 mm < x_comp_ < 24.200 mm). This focusing effect is caused by the geometric constriction of the channels, which are 3 orders of magnitude smaller than the chambers (as evidenced in the EFx profile from Fig. 5.A.1)

**Fig. 5.**
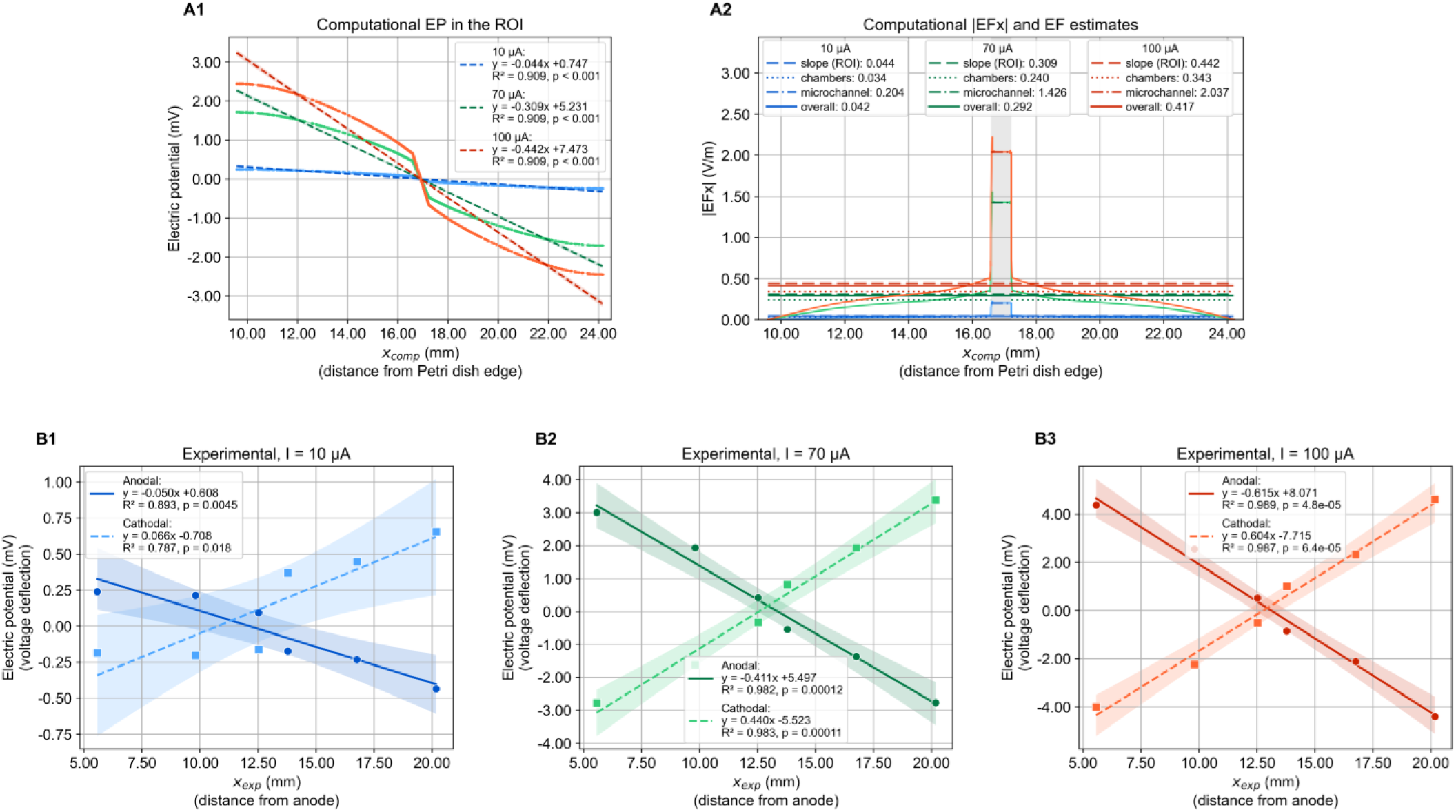
Petri dish + eNUVIO OMEGA-4 device computational model and experimental validation. All data are reported at z = 2.000 mm, y = 4.505 mm, as a function of longitudinal position (x) (x_exp_ = [5.56, 20.176] mm, computational model reference, x_comp_ = [9.59, 24.2] mm). In panels A1-2, points are COMSOL-derived nodal values. Where regression is shown, solid/colored lines are linear fits with the corresponding equation (y = EP), R², and p-value. Shaded bands are 95% confidence intervals on the fit. The slope of each trendline represents an estimated EFx. A1. Computational EP at 10, 70, and 100 µA. A2. Computational EFx at 10, 70, and 100 µA. Horizontal lines indicate three bulk-field estimates computed over the probe interval: the slope-based |EFx| (dashed), region-wise means (microchannels: dash-dot; chambers: dotted). B. Experimental EP under six distinct conditions: three current intensities (10, 70, 100 µA – B1, B2, B3), and two polarities (anodal and cathodal).

DCS-evoked EP was also experimentally validated in the complete setup. For all current intensities, a significant linear relationship between voltage deflection and the distance from the anode was observed in the system with the eNUVIO OMEGA-4 device (Fig. 5.B.1-3: R^2^ > 0.90, p<0.001, expect for I = 10 µA – 0.89 > R^2^ > 0.79, 0.004 < p < 0.05).

In this case, validation was restricted to the spatial domain corresponding to the eNUVIO OMEGA-4 device’s chambers: x_comp_ = [9.59, 24.2] mm (results summarized in Table 4).

The inclusion of the eNUVIO OMEGA-4 device creates a complex EF distribution. When comparing experimental results to the weighted mean of the simulated EFx within the measurement region (Figure 5.A.1), a relative difference of 0.17–0.37 was observed (Table 4), with the computational model consistently predicting lower EFx values. Comparison with the linear regression of the computationally derived EP revealed the same trend, with a relative difference from the experimental estimation of 0.12-0.33.

The insulating PDMS and narrow microchannels create sharp EF peaks within the channels (Fig. 5.A.2), which is confirmed when restricting the EFx analysis to the respective region. The experimental EFx estimation presents a relative difference of at least -2.10, when compared to computational microchannels’ EFx.

While the experimental measurement technique, which relies on probes with a larger diameter than the microchannels’ size, is unable to directly capture these hotspots, the overall EFx does not present an experimental underestimation when compared to the model’s prediction, which includes microchannels’ field contribution.

### Multi-compartment neuron model simulation

The COMSOL-derived EP distribution was mapped onto the multi-compartment MN model to determine whether the local field amplification observed in the microchannels was sufficient to alter MN excitability or directly evoke axonal APs (Fig. 6). Simulations were performed for three current amplitudes, 10, 70, and 100 µA, under both anodal and cathodal polarity conditions. Five neuronal placements were tested to account for positional variability within the chambers and microchannel region (Fig. 2).

**Fig. 6.**
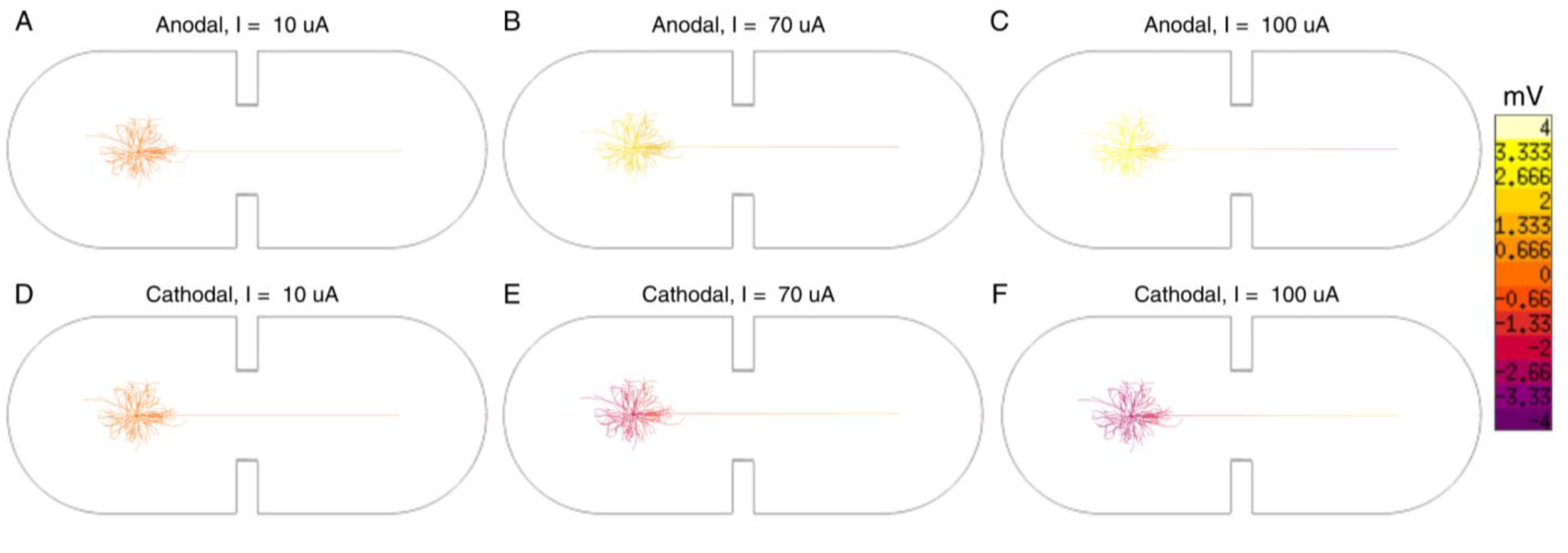
Extracellular EP applied to the MN model under different stimulation amplitudes and polarities. Representative extracellular potential distributions from COMSOL mapped onto the MN morphology in the central placement (Fig. 2. A.3.) for anodal and cathodal stimulation at 10, 70, and 100 µA. Panels A–C show anodal stimulation, and panels D–F show cathodal stimulation. The chamber outline indicates the position of the MN soma and dendritic tree in the first chamber, with the axon extending through the microchannels into the second chamber. Color gradient represents the EP in mV.

Despite the increased EF magnitude within the microchannels, DCS did not evoke an AP in the axonal segment passing through the microchannels under any tested condition. No axonal spike initiation was observed at any stimulation condition or any of the five neuronal placements. Instead, the applied EF produced only subthreshold membrane polarization. These findings suggest that, for the modelled MN morphology, axon geometry, and stimulation amplitudes tested here, the microchannel-induced field amplification was not sufficient to directly trigger an AP in the axonal segments passing through the microchannels.

DCS produced small, polarity-dependent changes in threshold-related MN excitability measures (Table 5). Relative to the baseline (I = 0 µA), anodal stimulation slightly reduced excitability, as indicated by increases in rheobase, recruitment current, and latency to peak. In contrast, cathodal stimulation slightly increased excitability, producing small decreases in rheobase, recruitment current, and latency (Table 5). These effects increased with stimulation amplitude but remained small in magnitude. At 100 µA, rheobase increased from 9.62 nA at baseline to 9.66 nA (SD ± 0.01) during anodal stimulation. Under 100 µA cathodal stimulation, rheobase decreased to 9.57 nA (SD < 0.01). Recruitment current followed a similar pattern, increasing from 9.95 nA at baseline to 10.00 nA during 100 µA anodal stimulation and decreasing to 9.90 nA during 100 µA cathodal stimulation (SD < 0.01).

**Table 5.** Electrophysiological properties under electric field stimulation. Values are mean ± standard deviation across five placements. I = 0 (µA) is a single baseline measurement (n=1), therefore no standard deviation is shown (RMP - resting membrane potential; AP amp - action potential amplitude; Rin - plateau input resistance; STD – standard deviation).

| ***I (µA)*** | ***Polarity*** | **RMP *(mV)*** | **AP amp (*mV)*** | **Latency to peak *(ms)*** | **Rheobase *(nA)*** | **Rin *(MΩ)*** | **F-I gain *(Hz/nA)*** | **Recruitment current *(nA)*** |
|---|---|---|---|---|---|---|---|---|
| 0 | - | -71.37 | 82.80 | 6.92 | 9.62 | 1.38 | 2.43 | 9.95 |
| 10 | Anodal | -71.37 ± 0.00* | 82.83 ± 0.00* | 6.95 ± 0.00* | 9.62 ± 0.00* | 1.38 ± 0.00* | 2.44 ± 0.00* | 9.95 ± 0.00* |
|  | Cathodal | -71.37 ± 0.00* | 82.85 ± 0.00* | 6.92 ± 0.00* | 9.61 ± 0.00* | 1.38 ± 0.00* | 2.42 ± 0.00* | 9.94 ± 0.00* |
| 70 | Anodal | -71.39 ± 0.00* | 82.82 ± 0.03 | 7.00 ± 0.00* | 9.65 ± 0.00* | 1.38 ± 0.00* | 2.28 ± 0.00* | 9.98 ± 0.00* |
|  | Cathodal | -71.35 ± 0.00* | 82.84 ± 0.01 | 6.87 ± 0.00* | 9.58 ± 0.00* | 1.38 ± 0.00* | 2.38 ± 0.00* | 9.92 ± 0.00* |
| 100 | Anodal | -71.40 ± 0.00* | 82.83 ± 0.03 | 7.02 ± 0.01 | 9.66 ± 0.01 | 1.38 ± 0.00* | 2.29 ± 0.00* | 10.00 ± 0.00* |
|  | Cathodal | -71.34 ± 0.00* | 82.84 ± 0.02 | 6.85 ± 0.00* | 9.57 ± 0.00* | 1.38 ± 0.00* | 2.36 ± 0.00* | 9.90 ± 0.00* |

\* STD < 0.01

Resting membrane potential (RMP), AP amplitude (AP amp), and plateau input resistance (Rin) were largely unaffected by extracellular stimulation. Across all stimulation conditions, RMP varied by less than 0.1 mV from baseline, AP amplitude remained close to 82.80 mV, and Rin remained approximately 1.38 MΩ. These results indicate that the applied EF primarily affected threshold-related excitability measures rather than producing broad changes in passive membrane properties or spike amplitude.

The frequency–current relationship showed a different pattern from the threshold measures. F–I gain decreased at higher stimulation amplitudes under both stimulation polarities. At 100 µA, F–I gain decreased from 2.43 Hz/nA at baseline to 2.29 Hz/nA during anodal stimulation and to 2.36 Hz/nA during cathodal stimulation (SD < 0.01). Thus, although cathodal stimulation reduced rheobase and recruitment current, it did not increase F–I gain. This suggests that the effects on spike threshold and repetitive firing gain were not identical in the model.

Across the five neuronal placements, the response pattern was highly consistent. Placement-dependent differences in excitability measures were small and did not alter the overall polarity-dependent trends. For example, at 100 µA, rheobase varied only from 9.66 to 9.67 nA across anodal placements and from 9.56 to 9.57 nA across cathodal placements, while recruitment current varied by less than 0.01 nA across placements.

PCA was performed on standardized electrophysiological variables to identify dominant axes of variation across stimulation conditions. The first two principal components accounted for the majority of variance in the dataset (PC1: 80.4%, PC2: 15.1%) and revealed a structured organization of stimulation conditions within multivariate electrophysiological space (Fig. 7A).

**Fig. 7.**
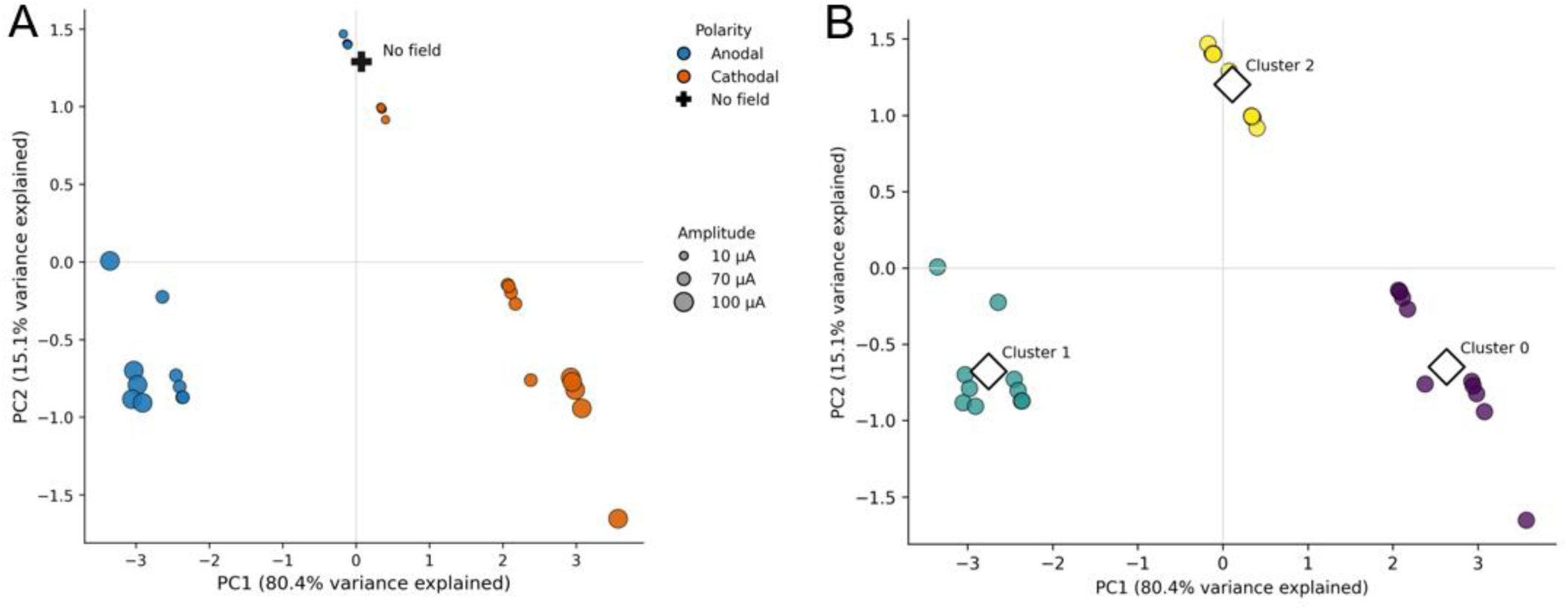
PCA and clustering reveal amplitude-dependent emergence of polarity-specific electrophysiological states. A. PCA projection of stimulation conditions colored by polarity and scaled by stimulation amplitude. B. K-means clustering results projected onto PCA space. Three major electrophysiological states were identified corresponding to: 0) Weak stimulation/no-field conditions 1) High-amplitude cathodal stimulation; 2) High-amplitude anodal stimulation. Cluster centroid positions within PCA space illustrate the separation of polarity-specific states at higher stimulation amplitudes.

Projection of individual stimulation conditions onto PCA space demonstrated that strong stimulation amplitudes produced distinct polarity-dependent electrophysiological states. Anodal stimulation at 70, 100 μA formed a discrete cluster separated from cathodal stimulation at the same amplitudes primarily along PC1 (Fig. 7A). In contrast, low-amplitude stimulation conditions (10 μA), irrespective of polarity, localize near the no-field condition.

The PCA loading matrix revealed that PC1 was dominated by variables associated with neuronal activation thresholds, including rheobase, latency to peak, recruitment current, and RMP (Table 6). Negative PC1 values corresponded to increased activation thresholds and delayed spike initiation, whereas positive PC1 values reflected enhanced excitability. While PC2 was driven primarily by FI Gain and input resistance (Table 6).

**Table 6.** PCA loading matrix for electrophysiological variables.

| ***Electrophysiological feature*** | **PC1 loading** | **PC2 loading** |
|---|---|---|
| RMP | 0.452 | -0.018 |
| Latency to peak | -0.451 | 0.015 |
| Rheobase | -0.451 | 0.009 |
| Rin | -0.355 | 0.515 |
| F-I gain | 0.242 | 0.856 |
| Recruitment current | -0.450 | 0.011 |

To determine whether stimulation conditions naturally segregate into discrete electrophysiological states, k-means clustering was performed across multiple cluster numbers (k = 2–6). Cluster quality metrics identified k = 3 as the optimal solution based on the best combination of values for silhouette score and cluster separation indices (Table 7).

**Table 7.** K-means cluster quality metrics across cluster numbers.

| **k** | **Silhouette** | **Calinski-Harabasz** | **Davies-Bouldin** |
|---|---|---|---|
| 2 | 0.609 | 51.2 | 0.554 |
| 3 | **0.738** | 153 | **0.357** |
| 4 | 0.677 | 135 | 0.586 |
| 5 | 0.627 | 146 | 0.651 |
| 6 | 0.662 | **162** | 0.566 |

The resulting clustering structure revealed three biologically interpretable groups within PCA space (Fig. 7B). One cluster consisted predominantly of high-amplitude anodal stimulation conditions (70, 100 μA), while a second cluster contained high-amplitude cathodal conditions at equivalent amplitudes. Importantly, the third cluster grouped together the no-field condition alongside low-amplitude stimulation conditions (10 μA) from both polarities.

Cluster centroid analysis further demonstrated that the no-field state occupied a position intermediate between the two high-amplitude polarity-dependent states, while remaining most closely associated with weak stimulation.

These findings suggest that low-amplitude DCS does not substantially alter MN electrophysiology, whereas stronger stimulation amplitudes induce stable and polarity-specific changes in MN excitability.

Permutation testing demonstrated that the observed clustering structure was highly unlikely to arise by chance. The observed silhouette score for the three-cluster solution was significantly greater than values obtained from randomized datasets (permutation p = 0.001).

Cluster membership showed significant association with both stimulation amplitude and polarity (Table 8). However, stimulation amplitude exhibited the strongest correspondence with cluster structure, consistent with the PCA organization in which weak stimulation conditions grouped near the no-field state regardless of polarity.

**Table 8.** Association metrics between clustering and stimulation parameters.

|  | **ARI** | **NMI** | **p-value** |
|---|---|---|---|
| Cluster vs Polarity | 0.397 | 0.504 | 0.0001 |
| Cluster vs Current Amplitude | 0.493 | 0.739 | 0.0001 |

These findings indicate that DCS induces polarity and amplitude-dependent electrophysiological changes. Weak stimulation produces minimal deviation from baseline neuronal state, whereas stronger stimulation amplitudes generate robust, polarity-specific MN excitability modulation.

## Discussion

### Macro-scale: 3D model of the in vitro system

Two *in vitro* configurations were modelled, each with distinct objectives. First, a simplified Petri dish-only setting was modelled to optimize the estimation of CM’s electrical conductivity. Then, we progress to a more complex apparatus by incorporating the eNUVIO OMEGA-4 microfluidic device. The EF profile obtained from the more complex setup was implemented in a cat MN multi-compartment model as a case study for future applications of an hybrid computational framework in the context of DCS to human MNs. Regardless of the intended use, both configurations showed a close agreement between simulated and experimentally derived EFx values, supporting the validity of the developed volume conductor models.

CM conductivity yielded a value of 0.99 S/m (SEM = 0.01 S/m) and was obtained by calculating the standard error-weighted mean of six individual conductivity estimations for six experimental conditions. Meneses et al. report CM conductivity values from eight studies on *in vitro* capacitively coupled systems for tissue engineering to corroborate the reported estimates of the EF in the CM (35). These values vary between 1.5 and 1.7 S/m, resulting in a relative difference to the estimated value between 0.55 and 0.75. This distinction can be explained by variation in CM composition in different experimental scenarios. This corroborates that conductivity estimation strategies should be experimentally validated to strengthen the robustness of computational model’s predictions. A cost-function-based conductivity inference method was previously applied by Huang et al., using intracranially recorded EPs and volume conductor current-flow models (55). For the model presented in this study, it is relevant to analyze and consider different conductivity inference methods such as the one applied by Huang et al.

In EFx validation in the simplified *in vitro* setup, minor discrepancies between simulated and experimental EFx were observed, with relative differences up to 0.15. This indicates that the model is capturing the expected DCS behavior in this apparatus. While this may provide a solid foundation to move to the more complex model including the eNUVIO OMEGA-4 device, it should be noted that if using the inferred CM conductivity value, a high experimental-computational agreement is expected, especially when restricting validation at a fixed height and length. In this line, analyzing how the model behaves when adding the microfluidic device will help us to infer the level of bias.

In the complete *in vitro* setup, the inclusion of a microfluidic device composed primarily of PDMS (a highly insulating material, see Table 2) and featuring microchannels between chambers introduces sharp EF peaks, as shown in Fig. 5. Moreover, a sharp mesh element transitions due to the inclusion of microchannels domain is present, which is reflected in a fair average element quality of 0.43. Chambers’ domain contains 524 volume element nodes, and the microchannels’ domain 189 nodes. The ratio between the number of nodes of each domain is not equivalent to the respective length proportion (chambers: 13.970 mm; channels: 0.640 mm). Hence, simply computing an arithmetic mean of EFx along the chambers + microchannels would result in a field overestimation, since the nodes contribution of the microchannels is overrepresented. To attenuate microchannel hotspot contribution, mean EFx along the designated ROI was computed as a weighted mean considered the length contribution of each domain.

Even after this EFx inference correction, when comparing experimental results to the weighted mean of the simulated EFx, a relative difference to the experimental results of 0.17–0.37 was observed (Table 4). The lack of an experimental-computational agreement can be explained by an oversimplification while assuming the inferred conductivity value. The CM conductivity (0.99 S/m) was computed considering a homogeneous EF distribution in a Petri-dish only apparatus, which is not observed when including the eNUVIO OMEGA-4. In the latter case, the field shows spatial heterogeneity, particularly along the z-axis (Fig. 4). An experimental validation restricted to z = 2.000 mm will not account for this phenomenon.

Regarding the defined EF target of 0.57 V/m (see *Methods, 3D computational model of the in vitro system, Considerations on tsDCS effects to reproduce in silico*), 100 µA was the current value that more closely reached the flagged EF value, while 10 µA resulted in a mostly negligible EF magnitude, EFx (computational) = 0.042 V/m. Considering the overall EFx, along chambers + microchannels region, 70 µA reached EFx (computational) = 0.292 V/m (relative difference of -0.95 from the target), while 100 µA reached 0.417 V/m (relative difference of 0.37 from the target). 70 and 100 µA resulting EFx surpass 0.15 V/m, a target established in modelling studies in tDCS that reproduced clinical settings with observed neuromodulatory effects (37,56,57). Previous studies have assumed tsDCS neuromodulation if the average E-field exceeds this value in the spinal cord (32,58).

However, the EF hotspot verified within the microchannels’ region should not be overlooked. Inside the microchannels (x_comp_ = [16.6, 17.2] mm), the mean EFx is 2.037 V/m for 100 µA, approximately 6-fold the values inside the chamber, (x_comp_ = [9.59, 16.6] mm and [17.2, 24.2] mm): 0.343 V/m for 100 µA (relative difference from the target of -0.66). Hence, the EP distribution from the macro-scale model was mapped onto the multi-compartment MN model, to investigate if this EF profile is sufficient to alter MN excitability, and if the EF amplification effect in the microchannels’ region could directly evoke axonal AP.

### Micro-scale: multi-compartment motoneuron model

The multi-compartment MN model predicted that the presence of EF magnitude peak within the microchannels, DCS was not sufficient to evoke an AP in the corresponding axonal segment under any tested condition. This indicates that, for the modelled MN morphology, axon diameter, and electrode configuration, the field generated by the selected stimulation range remains below the threshold for direct axonal recruitment. This is an important practical result for the experimental platform: the microfluidic device can reproduce tsDCS-relevant EF magnitudes without producing unwanted spike initiation in the axonal compartment.

However, the field did produce small, polarity-dependent changes in MN excitability. Low-amplitude stimulation (10 µA) did not significantly differ from the no-field condition, whereas higher amplitudes (70, 100 µA) produced clearer polarity-dependent effects. Anodal stimulation slightly increased rheobase, recruitment current, and latency to peak, consistent with reduced excitability, while cathodal stimulation produced the opposite pattern, lowering rheobase and recruitment current and shortening spike latency. RMP, AP amplitude, and Rin were largely unchanged, suggesting that the applied field did not globally alter passive membrane properties, but instead affected the current threshold required for recruitment.

The PCA and clustering analyses support that EF effects are polarity and stimulation amplitude-dependent. Conditions at 10 µA remained close to the no-field state, whereas 70, 100 µA produced distinct anodal and cathodal electrophysiological states. These multivariate results can be interpreted as evidence that stronger fields produce distinct but modest shifts in MN state, as assumed in FEM-based EF calculations.

The observed polarity dependent effect is consistent with previous studies. Ahmed showed that cathodal tsDCS increased spinal response amplitude and increased the excitability of the lateral funiculus tract and dorsal root fibers in mice (59). Bolzoni and Jankowska similarly found that local cathodal DC increased the excitability of primary afferents and MNs during stimulation (60). Human studies have also reported cathodal facilitation, including improved motor unit recruitment after cathodal transcutaneous spinal stimulation (61) and increased corticospinal transmission and voluntary motor output after tsDCS (62). These studies support the idea that cathodal DC can enhance excitability in some spinal and motor pathways.

However, this is not a universal rule as other studies report opposite patterns. In rats, Bączyk et al. (2019, 2020) found that anodal tsDCS increased MN excitability and firing properties, while cathodal stimulation produced weaker or inhibitory effects (44,63). Human studies are also mixed, with effects depending on individual anatomy, montage, stimulation intensity, spinal level, and the outcome measure being tested. One possible explanation is that DCS does not affect the whole neuron or SC uniformly. Its effect depends on which neuronal compartments are polarized. In the present model, the soma and dendrites were in one chamber and the axon extended approximately parallel to the EF through the microchannels to the second chamber. In this specific geometry, cathodal stimulation slightly lowered the recruitment threshold, while anodal stimulation raised it. In an intact SC, however, EF can simultaneously affect dorsal roots, ventral roots, interneurons, MNs, afferent terminals, and descending pathways. A polarity that depolarizes one compartment may hyperpolarize another, so the final measured response can differ between species, preparations, and stimulation montages.

Overall, the multicompartment model strengthens the main purpose of the study: to use validated FEM predictions to guide safe and interpretable in vitro DCS experiments. The model suggests that the selected stimulation configuration can expose MNs to tsDCS-relevant fields while avoiding direct axonal recruitment, even in the microchannels where the field is locally amplified. Moreover, the predicted polarity- and amplitude-dependent shifts in excitability indicate that the system can produce biologically meaningful subthreshold modulation. This supports the use of the platform for future experiments testing how DCS alters MN excitability in healthy and ALS-relevant iPSC-derived cultures.

## Conclusions

In this work, we experimentally validated FEM calculation of the EF induced by DCS stimulation applied to an *in vitro* system for iPSC-derived MN cultures. By combining macro-scale EF predictions, precise experimental microelectrode recordings, and micro-scale multi-compartment neuronal modelling, we present a multidisciplinary approach that allows safe and sustainable design of pre-clinical *in vitro* protocols aimed at studying neuronal mechanisms related to tsDCS.

First, using a simplified Petri dish-only apparatus, we estimated the CM conductivity (σ = 0.99 S/m) based on experimental measurements. Then, using a Petri dish + eNUVIO device setup, we created a macro-scale FEM model resulting in consistent EF predictions, with 17 to 37% relative difference from experimental values.

To strengthen our framework for optimization of *in vitro* DCS experiments, EF macro-scale predictions were applied to a multi-compartment MN model. At micro-scale level, we confirmed that the proposed DCS protocol produces polarity and amplitude-dependent changes, with no direct axonal recruitment of MNs.

In conclusion, an *in silico-in vitro* approach can provide evidence for tsDCS-related subthreshold modulation supporting targeted *in vitro* studies on DCS effects in MN cultures.

## List of Abbreviations

3D: tridimensional
AP: action potential
ALS: amyotrophic lateral sclerosis
ARI: Adjusted Rand Index
C9orf72: open reading frame 72 on chromosome 9
CM: culture medium
DC: direct current
DCS: direct current stimulation
EF: electric field
EP: electric potential
EPSP: excitatory postsynaptic potentials
FEM: finite element method
FR: fatigue-resistant
GMRES: Generalized minimal residual method
iPSC: induced pluripotent stem cell
MG: medial gastrocnemius
MN: motoneuron
NMI: Normalized Mutual Information
PCA: principal component analysis
PDMS: polydimethylsiloxane
ROI: region of interest
SC: spinal cord
SD: standard deviation
SE: standard error
SEM: standard error of the mean
SOD1: superoxide dismutase 1
TARDBP: Trans-Activation Response DNA-binding protein
tsDCS: trans-spinal direct current stimulation.

## Declarations

### Generative AI use

Parts of data analysis Python scripts and Jupyter Notebooks (code structure, plotting and documentation) were developed with the assistance of generative AI tools (Claude Opus 5.5, Anthropic; Gemini 3.5 Flash, Google). All code, numerical choices and results were reviewed, tested and validated by the authors, who take full responsibility for the content.

### Ethics approval and consent to participate

Not applicable.

### Availability of data and materials

The datasets used and/or analyzed during the current study are available from the corresponding author on reasonable request.

### Funding

B. Wasicki and M. Bączyk were funded by the National Science Centre, Poland, under the JPco-fuND2 Programme, 2022/04/Y/NZ4/00117 and NAWA Canaletto 2024 BPN/BIT/2024/1/00012. L. de Oliveira Pires, M. Krūmiņa and S. R. Fernandes were supported by FCT-Fundação para a Ciência e a Tecnologia, I.P. under grant UID/00645/2025 (doi: 10.54499/UID/00645/2025) and UID/PRR/00645/2025 (doi: 10.54499/UID/PRR/00645/2025), and DC4MND project JPND/0003/2022 (https://doi.org/10.54499/JPND/0003/2022). L. de Oliveira Pires was supported by FCT - Fundação para a Ciência e Tecnologia, I.P. by project reference 2024.00602.BD and DOI identifier https://doi.org/10.54499/2024.00602.BD. L. Brambilla, C.F. Valori and D. Rossi were supported by the JPND 2022 grant funding scheme (ERP-2022-23682561 - ERP-2022-JPND 22-DC4MND), the Programme Canaletto (PL25MO11), and the “Ricerca Corrente” funding scheme of the Italian Ministry of Health (to the Istituti Clinici Scientifici Maugeri—IRCCS).

### Authors’ contributions

Conceptualization: D.R., M.B., S.R.F.; methodology: D.R, M.B., S.R.F.; formal analysis: L.d.O.P., M.K., B.W.; investigation: all authors; writing the original draft: all authors; visualization: L.d.O.P., M.K., B.W.; supervision: D.R., M.B., S.R.F.; funding acquisition: D.R., M.B., S.R.F. All authors qualify for authorship, and all those who qualify for authorship are listed. All authors approved the final version of the manuscript.

## Notes

### Competing Interest Statement

The authors have declared no competing interest.

